# The thrombin-derived peptide TCP-25 reduces lipopolysaccharide-induced cytokine release from human dermal fibroblasts

**DOI:** 10.64898/2026.12.04.771310

**Authors:** Karl Wallblom, Manoj Puthia, Ann-Charlotte Strömdahl, Ganna Petruk, Artur Schmidtchen

**Author notes:** Corresponding author: Karl Wallblom, Division of Dermatology and Venereology, Department of Clinical Sciences Lund, Lund University, SE-22184 Lund, Sweden.

## Abstract

Excessive and persistent inflammation can impair wound healing. In addition to depositing extracellular matrix and mediating wound contraction, fibroblasts contribute to wound inflammation by producing cytokines and recruiting immune cells. We examined whether TCP-25, a synthetic thrombin-derived host-defense peptide currently in clinical development for topical wound treatment, could reduce the inflammatory response of primary neonatal human dermal fibroblasts (HDFn) to Gram-negative bacterial products. Lipopolysaccharide (LPS) from *Escherichia coli* induced dose-dependent secretion of IL-6 and IL-8. Multiplex analysis also showed that LPS (100 ng/mL) increased IL-1β, IL-13, TNF-α and IL-2 after 6 and 24 h, although these cytokines were present at lower concentrations. TCP-25 reduced all six cytokines in a dose-dependent manner, by 80–98% at 5 and 10 µM. TCP-25 (10 µM) also reduced IL-6 and IL-8 induced by *E. coli* conditioned media by approximately 90%. TAMRA-labeled TCP-25 showed cell-associated fluorescence in HDFn after 2 h, both with and without LPS. Western blotting showed that cell-associated peptide remained detectable for 24 h during continuous exposure but declined within 2 h after washout. These findings extend the reported anti-inflammatory activity of TCP-25 in immune cells to dermal fibroblasts and support further investigation of its potential effects on wound inflammation.

## 1 Background

An excessive and persistent inflammation may contribute to impaired wound healing,^1,2^ excessive scarring,^3^ and malignant transformation.^4,5^ Gram-negative bacteria, such as *Pseudomonas aeruginosa, Proteus mirabilis*, and *Escherichia coli* are common pathogens in several wound types,^6^ including pressure ulcers,^7^ epidermolysis bullosa wounds,^8,9^ and burn wounds.^10^ Their pathogen-associated molecular patterns (PAMPs), including lipopolysaccharide (LPS), can promote wound inflammation by activating Toll-like receptor (TLR) signaling and inducing pro-inflammatory cytokine production in cells of the wound bed.^11,12^

Host-defense peptides (HDPs) are an evolutionarily conserved part of innate immunity that counter such challenges by killing microbes and modulating host immune responses.^13^ Thrombin-derived C-terminal peptides (TCPs) are HDPs released by proteolytic cleavage of thrombin and are present in human wounds.^14,15^ TCP-25 (GKYGFYTHVFRLKKWIQKVIDQFGE) is a synthetic peptide that encompasses several of these naturally occurring peptide sequences. Experimental studies show that TCP-25 neutralizes LPS and binds CD14, limiting TLR4 signaling.^16,17^ It reduces NF-κB activation and pro-inflammatory cytokine release in monocytes and macrophages.^16,18^ It also reduces neutrophil activation and migration and attenuates responses to other microbial products such as lipoteichoic acid, peptidoglycan, and zymosan.^16,19,20^ In animal models, topical TCP-25 gel reduced bacterial load and local inflammation and improved wound healing.^21,22^ It was well tolerated in phase 1 studies involving healthy volunteers with suction blister wounds and patients with recessive dystrophic epidermolysis bullosa,^23,24^ and is now being evaluated in a phase 2/3 trial in epidermolysis bullosa (NCT06594393).

Dermal fibroblasts contribute to wound healing by recruiting and activating innate immune cells, producing pro-inflammatory cytokines, depositing extracellular matrix, and mediating wound contraction.^25–27^ Although TCP-25 has shown anti-inflammatory effects in several immune cell types, its effects on inflammatory responses in dermal fibroblasts remain unclear.

## 2 Questions addressed

What pro-inflammatory cytokines are secreted by neonatal human dermal fibroblasts (HDFn) following stimulation with LPS?

Can TCP-25 modulate the cytokine response of HDFn challenged with LPS or conditioned media from *E. coli*?

Does TCP-25 associate with HDFn, and if so, how does the cell-associated peptide signal change over time during continuous exposure and after washout?

## 3 Experimental design

### 3.1 Cell culture

Primary human dermal fibroblasts from neonatal foreskin (HDFn; cat. no. C-004-5C, Gibco, USA) were cultured in Dulbecco’s modified Eagle’s medium (DMEM; cat. no. 21063029, Gibco, USA) supplemented with 10% (v/v) fetal bovine serum (cat. no. A5256801, Gibco, USA) and 1% (v/v) antibiotic–antimycotic solution at 37 °C in a humidified atmosphere with 5% CO_2_. Cells at passages 3–8 were used. All treatments were performed in this complete medium.

### 3.2 Peptides and LPS

TCP-25 (GKYGFYTHVFRLKKWIQKVIDQFGE) was synthesized by solid-phase chemistry to >95% purity (AmbioPharm, North Augusta, USA). N-terminally tetramethylrhodamine (TAMRA)-labeled TCP-25 was obtained from BioPeptide (San Diego, USA). Identity and purity were confirmed by MALDI–TOF mass spectrometry. LPS from *E. coli* O111:B4 (cat.no. L3024, Sigma-Aldrich, USA) and *P. aeruginosa* (cat. no. L8643, Sigma-Aldrich, USA) were used.

### 3.3 Stimulation and TCP-25 treatment

For LPS dose–response experiments, HDFn were seeded in 24-well plates at a density of 1.2 × 10^4^ cells per well and cultured for 24 h (approximately 50% confluence) or 48 h (approximately 90% confluence). Cultures were then stimulated with 1–1000 ng/mL LPS from *E. coli* at both confluences or from *P. aeruginosa* at 90% confluence only. To assess the effect of TCP-25, HDFn were seeded in 24-well plates at a density of 2.5 × 10^4^ cells per well and cultured overnight to approximately 90% confluence and stimulated with 100 ng/mL *E. coli* LPS with or without 1–10 µM TCP-25 premixed for 5 min before addition. Supernatants were collected after 24 h, and for multiplex analysis, also after 6 h from separate wells. To assess viability, HDFn were seeded at 1 × 10^4^ cells per well in 96-well plates in triplicate, incubated overnight to approximately 90% confluence, and treated for 18 h under the same conditions as described for stimulation experiments above. Viability was then estimated using a standard protocol for the MTT reduction assay.^28^

To assess the response to conditioned media, *E. coli* ATCC 25922 was grown overnight at 37 °C with shaking in Todd–Hewitt broth. The culture was centrifuged (4000 × g, 10 min), and the supernatant was sterile-filtered (0.22 µm). HDFn seeded as in LPS-stimulation experiments described above were exposed for 24 h to 0.1% (v/v) *E. coli* conditioned media with or without 10 µM TCP-25.

### 3.4 Cytokine quantification

Interleukin-6 (IL-6) and interleukin-8 (IL-8) concentrations were quantified by ELISA using DuoSet kits (DY206 and DY208-05, R&D Systems, USA) according to the manufacturer’s protocol. Multiplex profiling of ten pro-inflammatory cytokines was performed with the V-PLEX® Proinflammatory Panel 1 Human Kit (K15049D-1, Meso Scale Discovery, Rockville, USA) on 1:2 diluted samples; samples with IL-8 above the quantification limit were reanalyzed in a separate IL-8 assay (U-Plex Biomarker Group 1 IL-8, cat no. C0060-2, Meso Scale Discovery, Rockville, USA) following 1:100 dilution.

### 3.5 Fluorescence and confocal microscopy

HDFn were seeded at 1.2 ×10^4^ cells per well onto 18-mm glass coverslips placed in 12-well plates and incubated overnight. Cells were treated with 5 µM TCP-25 containing 1% TAMRA-labeled TCP-25, with or without 100 ng/mL *E. coli* LPS, in a final volume of 1 mL complete culture medium per well. Cells were incubated at 37 °C for 2 h, washed three times with prewarmed PBS, and fixed with 3.7% formaldehyde for 15 min. Cells were then permeabilized with 0.1% Triton X-100 in PBS for 5 min. F-actin was stained with FITC-conjugated phalloidin (Invitrogen, Carlsbad, USA; 1:40 dilution of a 6.6 µM stock solution) for 15 min, followed by nuclear staining with DAPI (0.1 µg/mL) for 5 min. Coverslips were washed three times with PBS and mounted onto glass slides using an aqueous antifade mounting medium. Fluorescence images were acquired using a Zeiss Axio Scope A1 fluorescence microscope (Carl Zeiss, Oberkochen, Germany). Confocal microscopy of HDFn treated with TAMRA-labeled TCP-25 was performed separately, with full details in Fig. S4.

### 3.6 Western blotting

HDFn (3 ×10^5^ cells in a 6 cm Petri dish) were incubated with 10 µM TCP-25 for 2–24 h, or for 1 h followed by washing with PBS twice and culture in peptide-free medium for 0–24 h. Cells were then washed with PBS and lysed in lysis buffer (0.5% NP-40 in PBS) with protease inhibitors. Lysates (20 µg protein) were analyzed by Western blot using a rabbit antiserum against the thrombin C-terminal epitope VFRLKKWIQKVIDQFGE (1:1000; VFR17; Innovagen AB, Lund, Sweden).

### 3.7 Statistics

Data are from independent experiments performed on different days. Technical replicates (duplicate or triplicate wells) were averaged before statistical analysis. Each condition was compared with a single reference group (LPS or conditioned media alone, or untreated cells for viability) by ordinary one-way ANOVA with Dunnett’s multiple comparisons test, separately for each cytokine and time point. GraphPad Prism v11.1 (GraphPad Software, Boston, USA) was used for all statistical analyses and P ≤ 0.05 was considered statistically significant.

## 4 Results

### 4.1 Purified LPS triggers dose-dependent IL-6 and IL-8 secretion in dermal fibroblasts

In near-confluent HDFn (approximately 90% confluence), 24 h exposure to *E. coli* LPS (1– 1000 ng/mL) increased IL-6 and IL-8 concentrations in the culture supernatants (Fig. 1A–B). IL-6 and IL-8 concentrations increased at 10 ng/mL LPS and leveled off between 100 and 1000 ng/mL, with mean concentrations at 100 ng/mL approximately 5 and 7 times those in controls, respectively.

**Figure 1.**
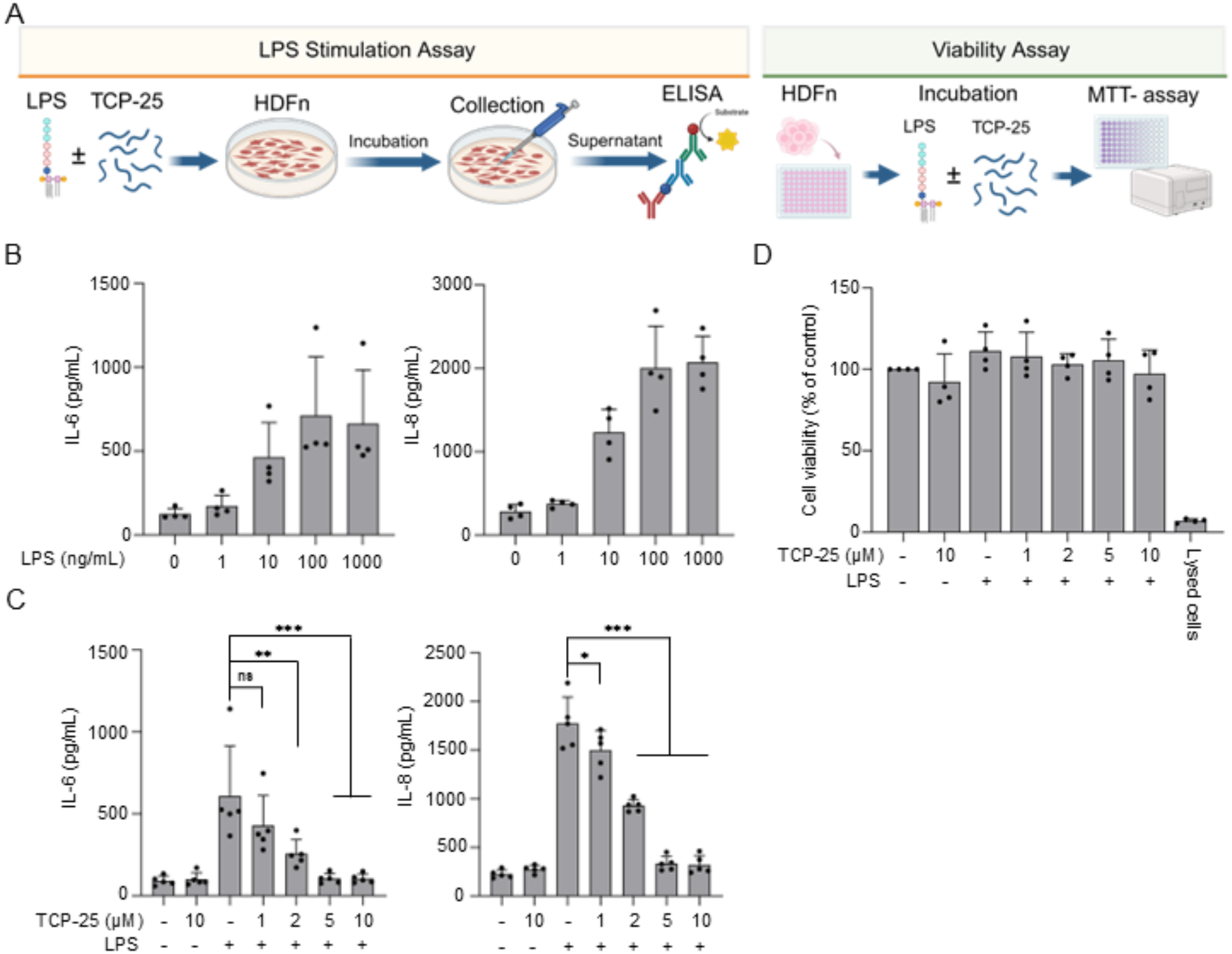
LPS induces IL-6 and IL-8 secretion in dermal fibroblasts, and TCP-25 reduces this response without detectable loss of viability. (A) Overview of the experimental setup (created with BioRender.com). (B) HDFn at approximately 90% confluence were stimulated for 24 h with 0–1000 ng/mL LPS from *Escherichia coli*. IL-6 and IL-8 in the culture supernatants were measured by ELISA (n = 4). (C) HDFn were stimulated for 24 h with 100 ng/mL LPS with or without 1–10 µM TCP-25, and IL-6 and IL-8 were measured by ELISA (n = 5). Cells treated with 10 µM TCP-25 alone served as a peptide control. (D) Cell viability after 24 h under the conditions in (C), measured by MTT assay and expressed as a percentage of untreated cells (n = 4). Lysed cells served as a positive control for cell death. Dots represent independent experiments, each plotted as the mean of two technical replicates. Bars show the mean + SD. Each TCP-25 concentration was compared with LPS alone (C), and each condition except lysed cells with untreated cells (D), by one-way ANOVA with Dunnett’s multiple comparisons test. *P ≤ 0.05, **P ≤ 0.01, ***P ≤ 0.001. ns, not significant.

Subconfluent cultures (approximately 50% confluence) showed a similar dose–response pattern, although absolute cytokine concentrations were lower than in near-confluent cultures (Fig. S1). LPS from *P. aeruginosa* induced a weaker cytokine response that was clearly apparent only at concentrations of 100 ng/mL or higher (Fig. S2). Based on these results, subsequent LPS stimulations used 100 ng/mL *E. coli* LPS.

### 4.2 TCP-25 reduces LPS-induced IL-6 and IL-8 secretion without detectable loss of viability

To test whether TCP-25 modulates the LPS-induced cytokine response, HDFn were stimulated for 24 h with 100 ng/mL *E. coli* LPS in the presence or absence of TCP-25 (1–10 µM; Fig. 1A). TCP-25 reduced IL-6 and IL-8 concentrations in the culture supernatants, with generally larger reductions at higher TCP-25 concentrations (Fig. 1C). The reduction at 1 µM was small and statistically significant only for IL-8. Compared with LPS alone, concentrations of both cytokines were about 50% lower at 2 µM and approximately 80% lower at 5 and 10 µM. At 5 and 10 µM, IL-6 concentrations were similar to those in unstimulated cultures. TCP-25 alone had little effect on IL-6 or IL-8 secretion. Cell viability, as measured by MTT, did not differ significantly from that of untreated cells under any condition (Fig. 1D).

### 4.3 TCP-25 suppresses additional LPS-induced cytokines and the response to *E. coli* conditioned media

To investigate whether LPS induced cytokines other than IL-6 and IL-8, we measured cytokine concentrations in HDFn culture supernatants at 6 and 24 h using a 10-plex panel (Fig. 2A). In addition to IL-6 and IL-8, LPS increased IL-1β, IL-13, TNF-α and IL-2 at both time points, although these remained at lower concentrations (1–11 pg/mL) (Fig. 2B). Mean concentrations of IFN-γ, IL-4, IL-10, and IL-12p70 were below 1 pg/mL after LPS stimulation (Fig. S3). Addition of TCP-25 reduced the concentrations of all six LPS-induced cytokines, with generally larger reductions at higher TCP-25 concentrations. At 5 and 10 µM, cytokine concentrations were 80–98% lower than with LPS alone, and the cytokine profile resembled that of unstimulated cells (Fig. 2C).

**Figure 2.**
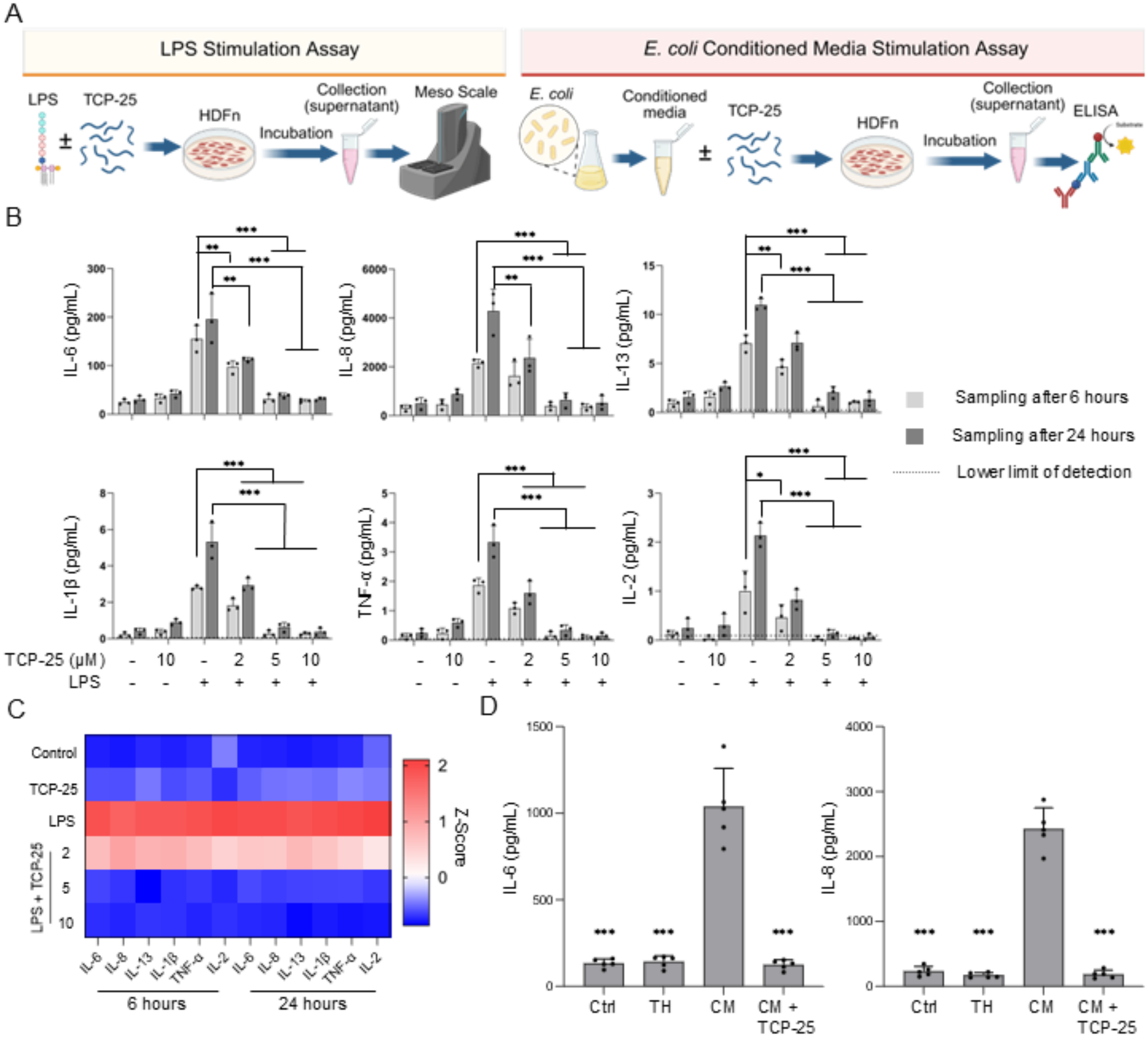
TCP-25 reduces multiple LPS-induced cytokines and the response to *Escherichia coli* conditioned media in dermal fibroblasts. (A) Overview of the experimental setup (created with BioRender.com). (B) HDFn were stimulated with 100 ng/mL *E. coli* LPS with or without 2, 5 or 10 µM TCP-25. Cytokines in the culture supernatants were measured after 6 h (light gray) and 24 h (dark gray) with the V-PLEX Proinflammatory Panel 1 (Meso Scale Discovery) (n = 3). The dotted line marks the lower limit of detection. The other cytokines in the panel (IFN-γ, IL-4, IL-10 and IL-12p70) had mean concentrations below 1 pg/mL in all conditions and are shown in Fig. S3. (C) Heat map of the data in (B). Z-scores were calculated for each cytokine and time point from the condition means. Red indicates concentrations above the mean across conditions, while blue indicates concentrations below it. (D) HDFn were exposed for 24 h to 0.1% (v/v) sterile-filtered conditioned media (CM) from *E. coli* ATCC 25922 with or without 10 µM TCP-25, and IL-6 and IL-8 were measured by ELISA (n = 5). Untreated cells (Ctrl) and cells exposed to 0.1% (v/v) Todd–Hewitt (TH) broth served as controls. Dots represent independent experiments, each plotted as the mean of two technical replicates. Bars show mean + SD. Each TCP-25 concentration was compared with LPS alone at the same time point (B), and each condition with *E. coli* conditioned media alone (D), by one-way ANOVA with Dunnett’s multiple comparisons test. *P ≤ 0.05, **P ≤ 0.01, ***P ≤ 0.001.

TCP-25 also reduced the response to a more complex bacterial stimulus. Conditioned media from *E. coli* ATCC 25922 (0.1% v/v, 24 h) increased IL-6 and IL-8 approximately 8- and 10-fold, whereas Todd–Hewitt broth alone did not. Addition of 10 µM TCP-25 reduced both cytokines by approximately 90%, to levels similar to those in unstimulated cells (Fig. 2D).

### 4.4 TCP-25 is detected in dermal fibroblasts, remains cell-associated during continuous exposure, and declines after washout

Fluorescence microscopy showed that TAMRA-labeled TCP-25 was associated with HDFn after 2 h of exposure (Fig. 3A, B). The distribution and apparent intensity of the TCP-25 signal were similar in the presence and absence of 100 ng/mL *E. coli* LPS. Additionally, confocal microscopy of HDFn exposed to TAMRA-labeled TCP-25 alone showed signal within the cell boundaries (Fig. S4).

**Figure 3.**
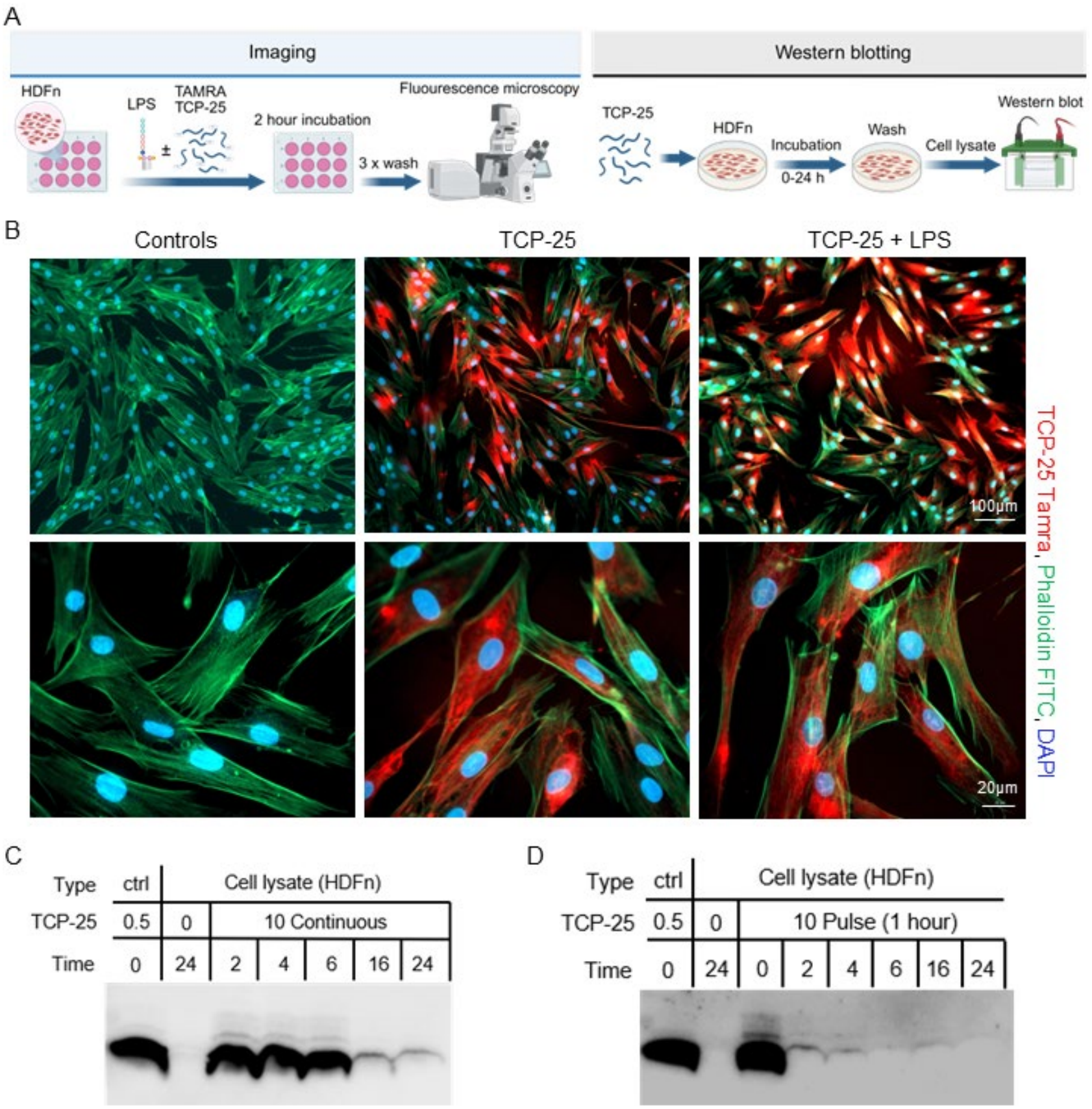
TCP-25 associates with dermal fibroblasts, remains cell-associated during continuous exposure, and declines after washout. (A) Overview of the experimental setup (created with BioRender.com). (B) Fluorescence micrographs of HDFn incubated for 2 h with 5 µM TCP-25 containing 1% TAMRA-labeled TCP-25 (red), with or without 100 ng/mL *E. coli* LPS. Cells were washed, fixed, permeabilized, and stained with phalloidin–FITC (green) and DAPI (blue). Untreated cells served as controls. The upper and lower rows show overview and higher-magnification images, respectively. The TAMRA signal is consistent with cellular uptake but does not by itself distinguish internalized from surface-bound peptide. (C, D) Western blots of HDFn lysates probed with a rabbit antiserum against the C-terminal TCP-25 epitope VFRLKKWIQKVIDQFGE. In (C), cells were incubated with 10 µM TCP-25 for 2–24 h. In (D), cells were exposed to 10 µM TCP-25 for 1 h, washed and cultured in peptide-free medium for 0–24 h. In both (C) and (D), cells were washed with PBS before lysis, so the blots show cell-associated peptide, which may be internalized or bound to the cell surface. Lysates of untreated cells cultured for 24 h served as negative controls, and 0.5 µg TCP-25 (ctrl) as a positive control. Images are representative of two independent experiments (n=2). Blots are cropped and representative of three independent experiments (n=3), and full-length blots from all three are shown in Fig. S5.

To follow cell-associated TCP-25 over time, washed cells were analyzed by Western blotting with an antiserum against the C-terminal TCP-25 epitope (Fig. 3C, D). Whole blots from all three experiments are shown in Fig. S5. During continuous exposure to 10 µM TCP-25, a strong band was present from 2 to 6 h, and the peptide remained detectable, although the signal was weaker, at 16 and 24 h (Fig. 3C). When cells were exposed to TCP-25 for 1 h and then washed, the signal was strong immediately after washout but had decreased by 2 h (Fig. 3D).

## 5 Conclusions & perspectives

LPS-stimulated HDFn secreted predominantly IL-6 and IL-8. Increased secretion of these cytokines after LPS stimulation has also been reported in adult dermal fibroblasts (Table 1). IL-1β, IL-13, TNF-α and IL-2 also increased, but only to low pg/mL concentrations. The functional relevance of these increases at the concentrations detected, and whether they reflect direct or secondary responses to LPS, remain unclear. LPS is thought to act on dermal fibroblasts mainly through TLR4,^27,29^ whose signaling helps initiate physiological wound healing.^11^ However, TLR4 signaling has also been implicated in sustained inflammation in hard-to-heal wounds^11,12^ and in hypertrophic scarring.^30,31^

**Table 1.** Selected published *in vitro* studies of cytokine and chemokine production by human dermal fibroblasts stimulated with LPS.

| **Cytokine or chemokine** | **LPS response in this study** | **Increase in previous studies** | **No increase in previous studies** |
|---|---|---|---|
| IL-6 | Increased | **Adult<sup>a</sup>**<sup>30,31,35–41</sup><br>**Neonatal**<sup>42–45</sup><br>**Age not reported**<sup>27,46–48</sup> | **Adult**<sup>29</sup> |
| IL-8 | Increased | **Adult<sup>a</sup>**<sup>29–31,35,36,38,39,41,49</sup><br>**Neonatal**<sup>43,50</sup><br>**Age not reported**<sup>27,46,47</sup> |  |
| IL-13 | Increased |  | **Adult<sup>a</sup>**<sup>39</sup> |
| IL-1β | Increased | **Adult<sup>a</sup>**<sup>31,39,40,51</sup><br>**Neonatal**<sup>43,44</sup><br>**Age not reported**<sup>48</sup> | **Adult**<sup>29,41</sup> |
| TNF-α | Increased | **Neonatal**<sup>43</sup><br>**Age not reported**<sup>47,48</sup> | **Adult**<sup>29,41</sup><br>**Neonatal**<sup>42,50</sup><br>**Age not reported**<sup>46</sup> |
| IL-10 | Increased but <1 pg/mL | **Neonatal**<sup>44</sup> | **Adult**<sup>29,41</sup><br>**Neonatal**<sup>42,50</sup> |
| IFN-γ | Increased but <1 pg/mL | **Adult<sup>a</sup>**<sup>31,39</sup> | **Adult**<sup>41</sup> |
| IFN-β | Not measured | **Neonatal**<sup>50</sup> | **Adult**<sup>29</sup> |
| IFN-α | Not measured |  | **Adult**<sup>35</sup><br>**Neonatal**<sup>50</sup> |
| MCP-1 | Not measured | **Adult<sup>a</sup>**<sup>29–31,35,39,49</sup><br>**Neonatal**<sup>42</sup> |  |
| IL-18 | Not measured |  | **Adult**<sup>51</sup> |
| IL-1 | Not measured |  | **Age not reported**<sup>46</sup> |
| IL-1α | Not measured |  | **Adult**<sup>41</sup> |

Responses in this study were assessed after stimulation with 100 ng/mL LPS for 6 and 24 h. Previous studies are grouped by donor age and whether increased cytokine or chemokine secretion was reported after LPS stimulation. “No increase” includes studies reporting undetectable secretion. Only results from fibroblasts derived from normal skin or healthy control populations are summarized.
<sup>a</sup> Includes studies with child or adolescent donors: Wang et al. (2011), Shi et al. (2021), and Xu et al. (2023)

TCP-25 reduced all six LPS-induced cytokines and suppressed the response to *E. coli* conditioned media, a more complex bacterial stimulus. These effects are consistent with the previously described binding of TCP-25 to LPS and CD14,^16,17^ although the mechanism in fibroblasts was not examined here. TAMRA-labeled TCP-25 was detected in HDFn after 2 h, with a similar apparent distribution in the presence or absence of *E. coli* LPS, suggesting that LPS did not visibly alter peptide association with the cells. Confocal microscopy showed TAMRA-labelled TCP-25 signal within the cells, which is consistent with cellular uptake.TCP-25 uptake has previously been shown in monocytes, macrophages and neutrophils.^16,20,32^ As observed in macrophages,^32^ the cell-associated TCP-25 signal declined during prolonged exposure and after washout, but whether this reflected intracellular degradation or release from fibroblasts was not determined.

Because LPS from *P. aeruginosa*, a common wound pathogen, induced a weaker cytokine response than *E. coli* LPS, TCP-25 was tested only against *E. coli* products. Its effect on fibroblast responses to *P. aeruginosa* and other Gram-negative bacteria remains to be determined. In addition, fibroblast monocultures do not reproduce the clinical wound environment, which includes biofilms, hypoxia and interactions with immune cells and keratinocytes.^33^

Nevertheless, suppression of fibroblast inflammatory responses could contribute to the reduced wound inflammation reported with topical TCP-25 in animal models^21,22^ and in human epidermal wounds.^34^ The effective *in vitro* concentrations (2–10 µM, approximately 6–31 µg/mL) were substantially lower than the TCP-25 concentrations evaluated in gel formulations clinically (0.86–8.6 mg/mL).^23,24^ Although intact TCP-25 has been detected in porcine wound fluid 24 h after topical TCP-25 gel application,^21^ the concentrations reaching dermal fibroblasts in human wounds remain unknown. Further studies in wound-derived fibroblasts and more complex translational wound models should determine whether modulating fibroblast responses to Gram-negative bacterial products can improve healing in complex wounds with persistent inflammation.

In conclusion, TCP-25 reduced pro-inflammatory cytokine secretion by human dermal fibroblasts exposed to *E. coli* LPS or conditioned media, extending its reported anti-inflammatory activity to these cells.

## 6 Acknowledgments

We acknowledge the Lund University Bioimaging Centrum (LBIC) for access to confocal microscopy facilities.

GPT models (OpenAI, San Francisco, USA) were used in parts of this manuscript to suggest language edits and to assist with grammar, clarity, and error checking. All suggested changes were critically reviewed and edited by the authors. The authors take full responsibility for all content and interpretations.

## 6.1 Data availability statement

The data that support the findings of this study are available from the corresponding author upon reasonable request.

## 6.2 Funding

This work was supported by grants from the Swedish Research Council (projects 2020-02016 and 2025-02401), Edvard Welanders Stiftelse and Finsenstiftelsen (Hudfonden), the Royal Physiographic Society, Österlund Foundation, Xinnate AB, and the Swedish Government Funds for Clinical Research (ALF).

## 6.3 Author contributions

The following authors contributed to each of the following roles (defined according to the CRediT taxonomy): Conceptualization and design of methodology, KW MP, GP and AS; formal analysis (statistics), KW; investigation (performing experiments and data collection) and validation, KW, MP, GP and ACS; data curation, KW; writing (original draft preparation), KW; writing (review and editing), KW, MP, GP, ACS, and AS; visualization, KW, MP and GP; supervision, KW and AS; project administration, KW and AS; funding acquisition, AS. All authors have read and agreed to the submitted version of the manuscript.

## 6.4 Conflict of interest

AS is a founder of and holds shares in in2cure AB, a parent company of Xinnate AB, which holds patents for TCP-25. The other authors declare no conflict of interest.

