## Supplementary figures for "The thrombin-derived peptide TCP-25 reduces lipopolysaccharide-induced cytokine release from human dermal fibroblasts"

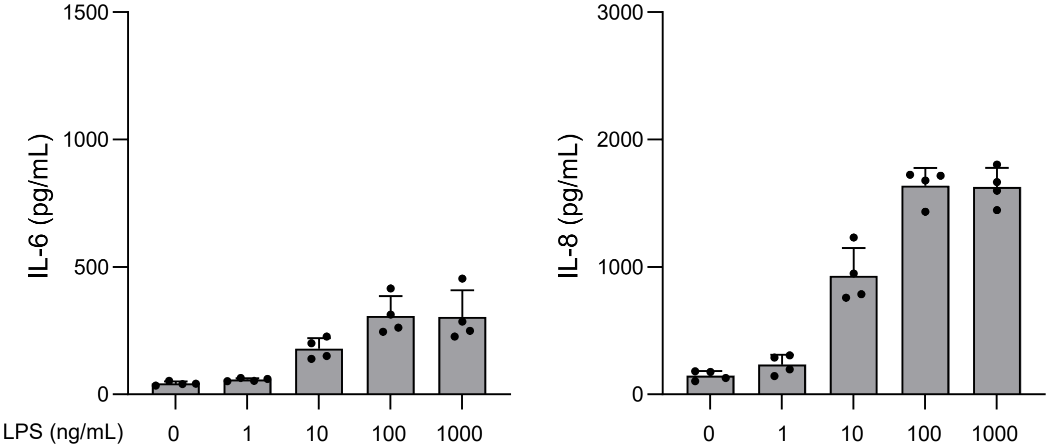


**Supplementary Figure 1**. **Subconfluent dermal fibroblasts secrete IL-6 and IL-8 in response to LPS in a dose-dependent manner.**
Neonatal human dermal fibroblasts (HDFn) at approximately 50% confluence were exposed to 0–1000 ng/mL *E. coli* LPS for 24 h. IL-6 (left) and IL-8 (right) concentrations in the culture supernatants were measured by ELISA. Dots represent independent experiments (n = 4), each plotted as the mean of two technical replicates. Bars show mean + SD.

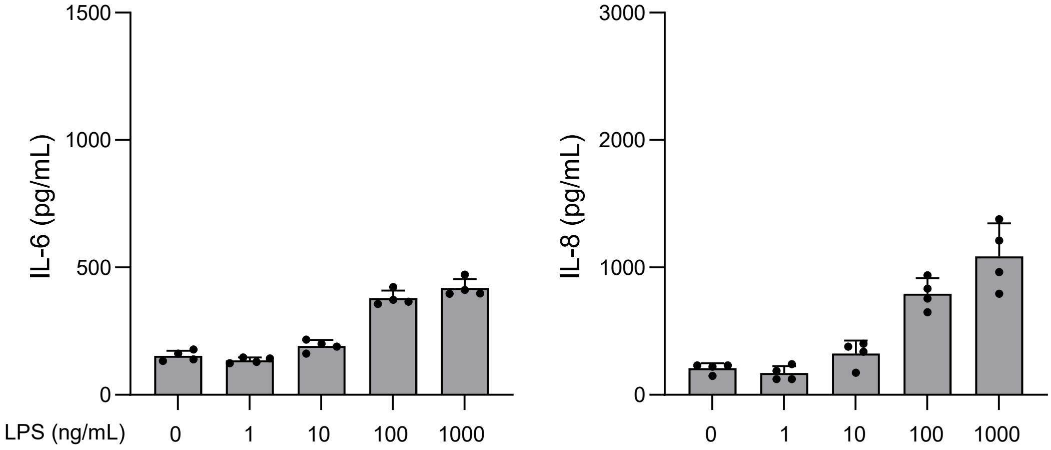


**Supplementary Figure 2**. **LPS from *Pseudomonas aeruginosa* induces IL-6 and IL-8 secretion in dermal fibroblasts.**

Neonatal human dermal fibroblasts (HDFn) at approximately 90% confluence were stimulated for 24 h with 0–1000 ng/mL LPS from *P. aeruginosa*. IL-6 (left) and IL-8 (right) in the culture supernatants were measured by ELISA. Dots represent independent experiments (n = 4), each plotted as the mean of two technical replicates. Bars show mean + SD.

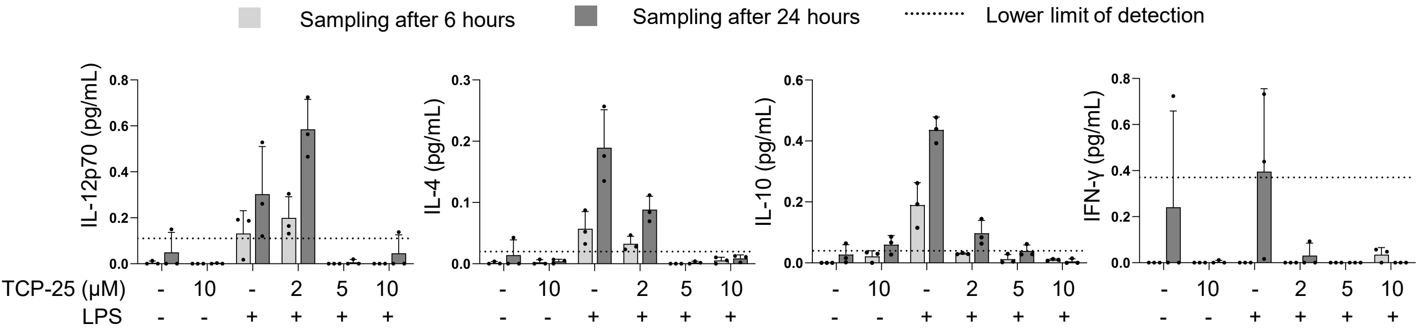


**Supplementary Figure 3**. **IFN-γ, IL-4, IL-10 and IL-12p70 remain below 1 pg/mL in dermal fibroblasts stimulated with LPS, with or without TCP-25.**

Neonatal human dermal fibroblasts (HDFn) were stimulated with 100 ng/mL *E. coli* LPS with or without 2, 5 or 10 μM TCP-25. Cells treated with 10 μM TCP-25 alone and untreated cells served as controls. Cytokines in the culture supernatants were measured after 6 h (light gray) and 24 h (dark gray) with the V-PLEX Proinflammatory Panel 1 (Meso Scale Discovery). The dotted line marks the lower limit of detection. Dots represent independent experiments (n = 3), each plotted as the mean of two technical replicates. Bars show mean + SD.

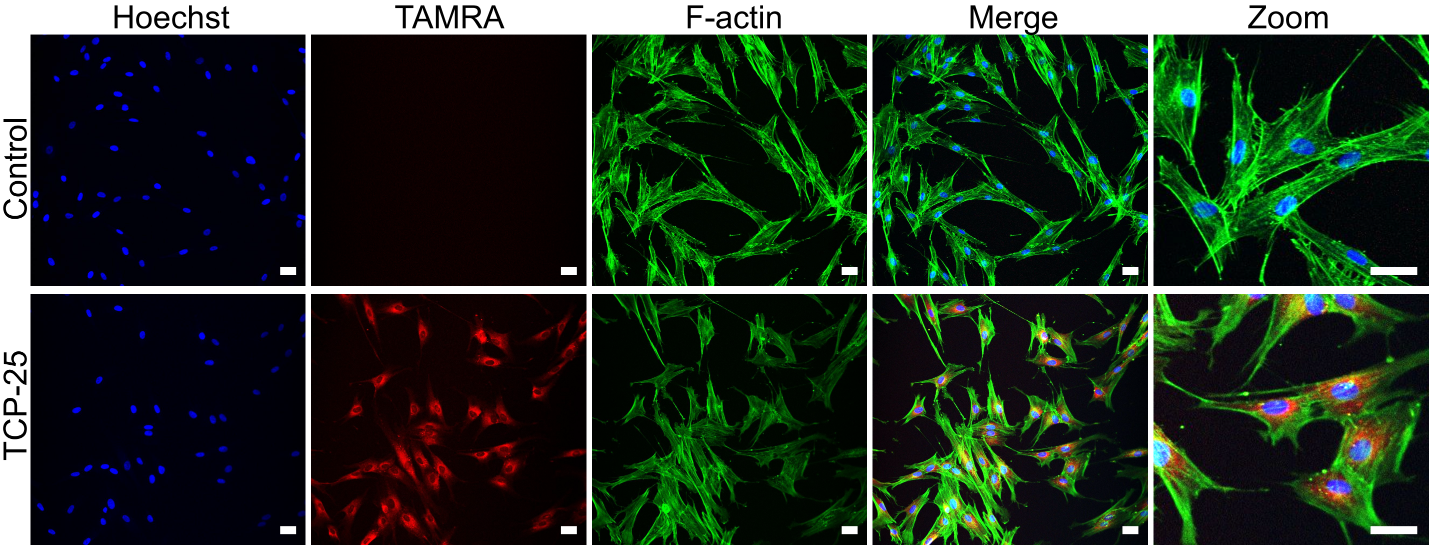


**Supplementary Figure 4**. **Confocal microscopy shows TAMRA-labelled TCP-25 within dermal fibroblasts.**

Neonatal human dermal fibroblasts **(**HDFn) were seeded at 10,500 cells/well on glass-bottom 8-well µ-slides and incubated overnight. Cells were then incubated with 5 µM TAMRA-labeled TCP-25 for 2 h, with untreated cells as controls. After washing with PBS, cells were fixed with 4% PFA for 15 min, washed three times with PBS, permeabilized with 0.1% Triton X-100 for 10 min, and washed again. Cells were stained with Hoechst (nuclei) and Alexa Fluor 488 phalloidin (F-actin) for 20 min, then washed three times with PBS before imaging. Imaging was performed using a Nikon A1+ confocal on a TiE inverted microscope (Nikon, Tokyo, Japan) with GaAsP detectors, using a 20× Plan Apo λs objective. Hoechst (nuclei), TAMRA-labelled TCP-25 and Alexa Fluor 488 phalloidin (F-actin) were excited at 405, 544 and 488 nm, respectively. Images were acquired in NIS-Elements (Nikon, Tokyo, Japan) and further processed in ImageJ2 (v2.16.0/1.54p). One representative image of three different experiments is shown (n=3). Scale bars, 10 µm.

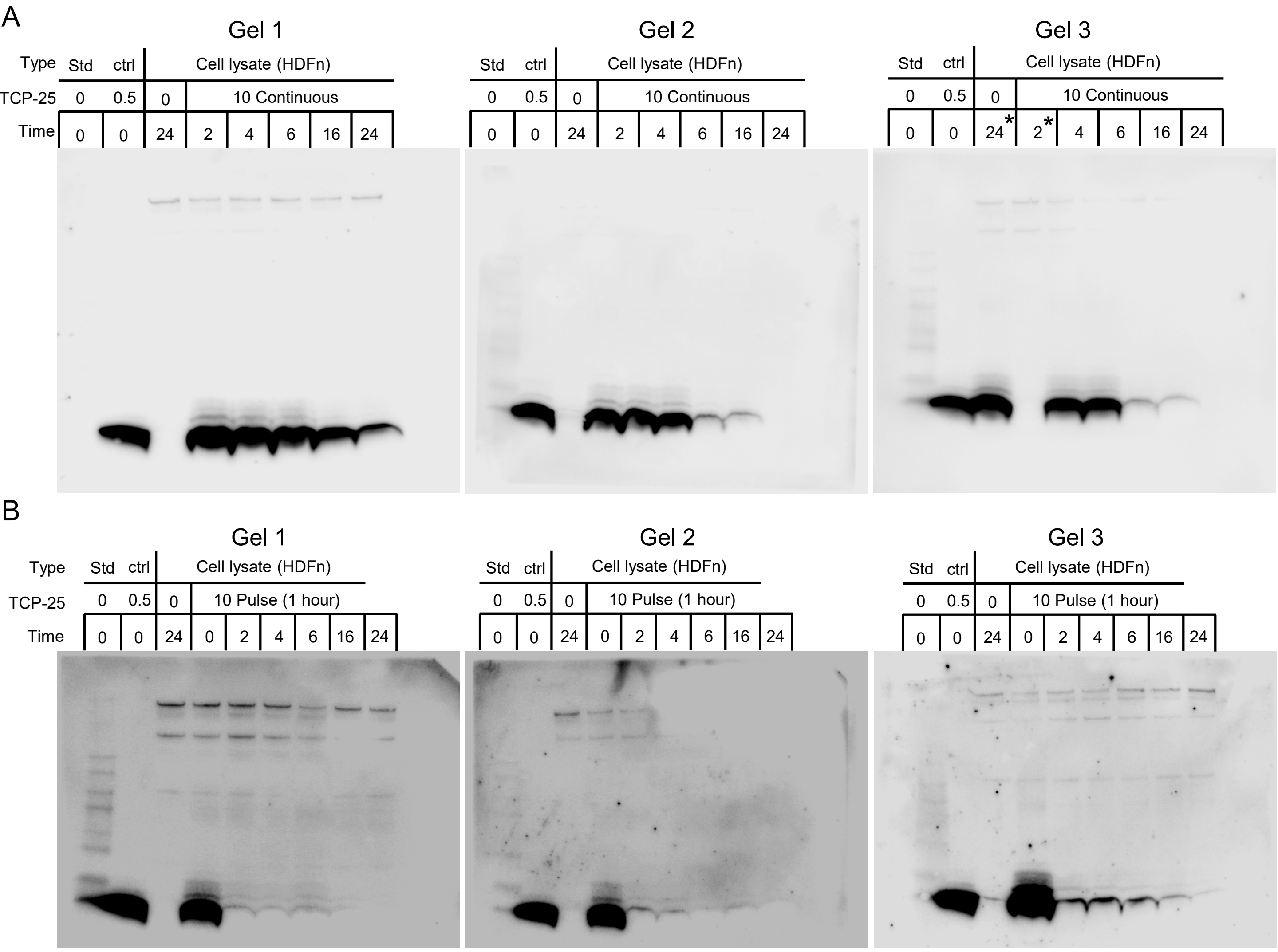


**Supplementary Figure 5**. **Uncropped Western blots of cell-associated TCP-25 in dermal fibroblasts from three independent experiments.**

HDFn were (A) incubated with 10 µM TCP-25 for 2–24 h or (B) exposed to 10 µM TCP-25 for 1 h, washed and cultured in peptide-free medium for 0–24 h. Cells were washed with PBS before lysis, and lysates were probed with a rabbit antiserum against the C-terminal TCP-25 epitope VFRLKKWIQKVIDQFGE. Gels 1–3 are from independent experiments. In the lane headers, TCP-25 is given in µg for ctrl and in µM for cell treatments, and time is the incubation time (A) or the time after wash-out (B) in hours. Lysates of untreated cells cultured for 24 h served as negative controls, and 0.5 µg TCP-25 (ctrl) as positive control. *In gel 3 of the continuous-exposure series, the lysates of untreated cells and of cells incubated for 2 h were loaded in each other's lanes. Lane labels show the planned loading order. Std, molecular weight standard.
